# CPK2-MIZ1-ECA1 Phosphoregulatory Module Coordinates Calcium Signaling and ABA Distribution to Fine-Tune Root Hydrotropism

**DOI:** 10.64898/2026.12.23.775992

**Authors:** Xiaoju Liang, Weifeng Xu, Jiansheng Liang, Yeling Zhou

**Affiliations:** Guangdong Provincial Key Laboratory for Plant Epigenetics, College of Life Sciences and Oceanography, Shenzhen University, Shenzhen, 518060, China; Department of Biology, School of Life Sciences, Southern University of Science and Technology (SUSTech), Shenzhen, 518055, China; College of Resources and Environment, Fujian Agriculture and Forestry University, Fuzhou, 350002, China

## Abstract

Plant roots adapt to spatial variation in soil water through hydrotropism, yet how calcium and abscisic acid (ABA) are coordinated during this response remains unclear. Using a split agar-sorbitol system and the genetically encoded ABA sensor, we show that hydrostimulation induces preferential ABA accumulation in cortical cells on the dry side of meristematic and elongation zones of *Arabidopsis thaliana* roots. Elevating cytosolic Ca^2+^, either pharmacologically with cyclopiazonic acid or genetically through loss of the ER-localized Ca^2+^-ATPase ECA1, enhances hydrotropic sensitivity and amplifies ABA asymmetry. We further identify the calcium-dependent protein kinase CPK2 as a key modulator of this pathway, with the loss-of-function *cpk2* mutant displaying enhanced hydrotropic bending and increased ABA asymmetry, resembling conditions of elevated cytosolic Ca^2+^. Biochemical analyses show that CPK2 phosphorylates MIZ1 at Ser25, strengthening its association with ECA1 and its inhibition of pump activity. Genetic complementation experiments supported a role for MIZ1 phosphorylation at Ser25 in MIZ1 function *in planta*. The *miz1 cpk2* and *miz1 eca1* double mutant and the *miz1 cpk2 eca1* triple mutant resembled *miz1* in their hydrotropic response, indicating that MIZ1 is required for the enhanced bending observed upon loss of CPK2 or ECA1. Together, these findings support a model in which the CPK2-MIZ1-ECA1 phosphoregulatory module links cytosolic Ca^2+^ signaling with asymmetric ABA accumulation, providing insights into how plant roots integrate hormonal and ionic signals to track water availability.

**One-sentence summary:** A phosphoregulatory module CPK2-MIZ1-ECA1 integrates calcium signaling with asymmetric ABA distribution to regulate root hydrotropism.

## Introduction

Due to their sessile lifestyle, terrestrial plants have evolved remarkable developmental plasticity to cope with fluctuating environmental conditions. The root system functions as a dynamic foraging organ, using tropic responses to navigate the soil in search of water and nutrients (Goyal et al., 2013; Dietrich, 2018). Among these responses, root hydrotropism, the directional growth towards moisture gradients, is a critical survival strategy under water-limiting conditions (Eapen et al., 2005). The molecular machinery underlying this response is complex, requiring integration of biophysical sensors, hormone redistribution, and calcium (Ca^2+^) signaling to translate a moisture gradient into differential growth (Dietrich et al., 2017; Shkolnik et al., 2018; Chang et al., 2019).

The phytohormone abscisic acid (ABA) is a central regulator of root hydrotropism. The ABA-deficient mutant *aba1-1* exhibits reduced hydrotropic bending, a phenotype rescued by exogenous ABA (Takahashi et al., 2002). Subsequent work using ABA signaling mutants and tissue-specific complementation revealed that ABA signaling within the root cortex is specifically required for water tracking (Antoni et al., 2013). Recent evidence points to a dynamic, spatially organized role for ABA. For instance, hydrostimulated tomato roots display asymmetric expression of ABA-responsive genes on the dry versus wet side (Li et al., 2024), and disruption of ABA signaling regulators can unexpectedly enhance hydrotropic sensitivity (Miao et al., 2021). However, the spatiotemporal dynamics of endogenous ABA distribution during the early phases of hydrotropism have not been directly characterized.

In parallel, cytosolic calcium ([Ca^2+^]_cyto_) serves as an essential second messenger in this pathway. MIZU-KUSSEI1 (MIZ1) is required for hydrotropism but dispensable for gravitropism (Kobayashi et al., 2007), and functions by binding to and inhibiting the endoplasmic reticulum (ER)-localized Ca^2+^-ATPase ECA1. This inhibition limits Ca^2+^ reuptake into the ER, thereby generating the asymmetric [Ca^2+^]_cyto_ signature required for root bending (Shkolnik et al., 2018). Although ABA has been reported to transcriptionally induce *MIZ1* (Moriwaki et al., 2012), MIZ1 itself lacks enzymatic activity, raising the question of how its interaction with ECA1 is regulated at the post-translational level to enable timely and reversible signaling.

Although ABA and Ca^2+^ are known to act together in various stress responses (Edel and Kudla, 2016), it is not clear how changes in cytosolic Ca^2+^ relate to the spatial distribution of ABA during root hydrotropism. Here, we used a genetically encoded ABA sensor to show that ABA accumulates preferentially in cortical cells on the dry side of hydrostimulated roots. Pharmacological inhibition or generic loss of ECA1 amplified this asymmetry, as did loss of the calcium-dependent protein kinase CPK2. We further showed that CPK2 phosphorylates MIZ1 at Ser25, enhancing MIZ1 binding to and inhibition of ECA1. This indirect inhibitory effect contrasts with the previously reported activation of ECA1 through direct phosphorylation by CPK2. Together, these findings identify distinct routes by which CPK2 regulates ECA1 and support a model coordinating Ca^2+^ signaling and ABA asymmetry to ensure precise root adaptation to water availability.

## Results

### Asymmetric ABA distribution drives root hydrostimulation

Previous studies have implicated ABA signaling in plant root hydrotropism (Takahashi et al., 2002; Miao et al., 2021; Li et al., 2024). Since hydrostimulation triggers gradient distributions of proton, Ca^2+^ and cytokinin (Shkolnik et al., 2018; Chang et al., 2019; Miao et al., 2021), we hypothesized that ABA also exhibits a differential distribution. Utilizing a split agar-sorbitol system (ASS) (Takahashi et al., 2002) to establish a water potential gradient (Figure 1A), we first confirmed the necessity of ABA. Co-treatment with the ABA synthesis inhibitor nordihydroguaiaretic acid (NGDA) reduced root curvature in a dose-dependent manner (Figure 1B). Moreover, the ABA biosynthesis mutants, *nced2*, *nced3, aba2-1*, and *aba3-1*, displayed significantly impaired hydrotropic responses compared to wild-type (WT) Col-0 (Figure 1C), whilst other ABA mutants with perturbated ABA levels or transport showed similar root water tracking as Col-0 (Figure S1A). Quantitative RT-PCR revealed that rate-limiting biosynthesis genes (*NCED3*, *ABA2* and *ABA3*) were notably upregulated upon hydrostimulation (Figure S1B and S1C), confirming that *de novo* synthesis is essential for root water tracking.

**Figure 1.**
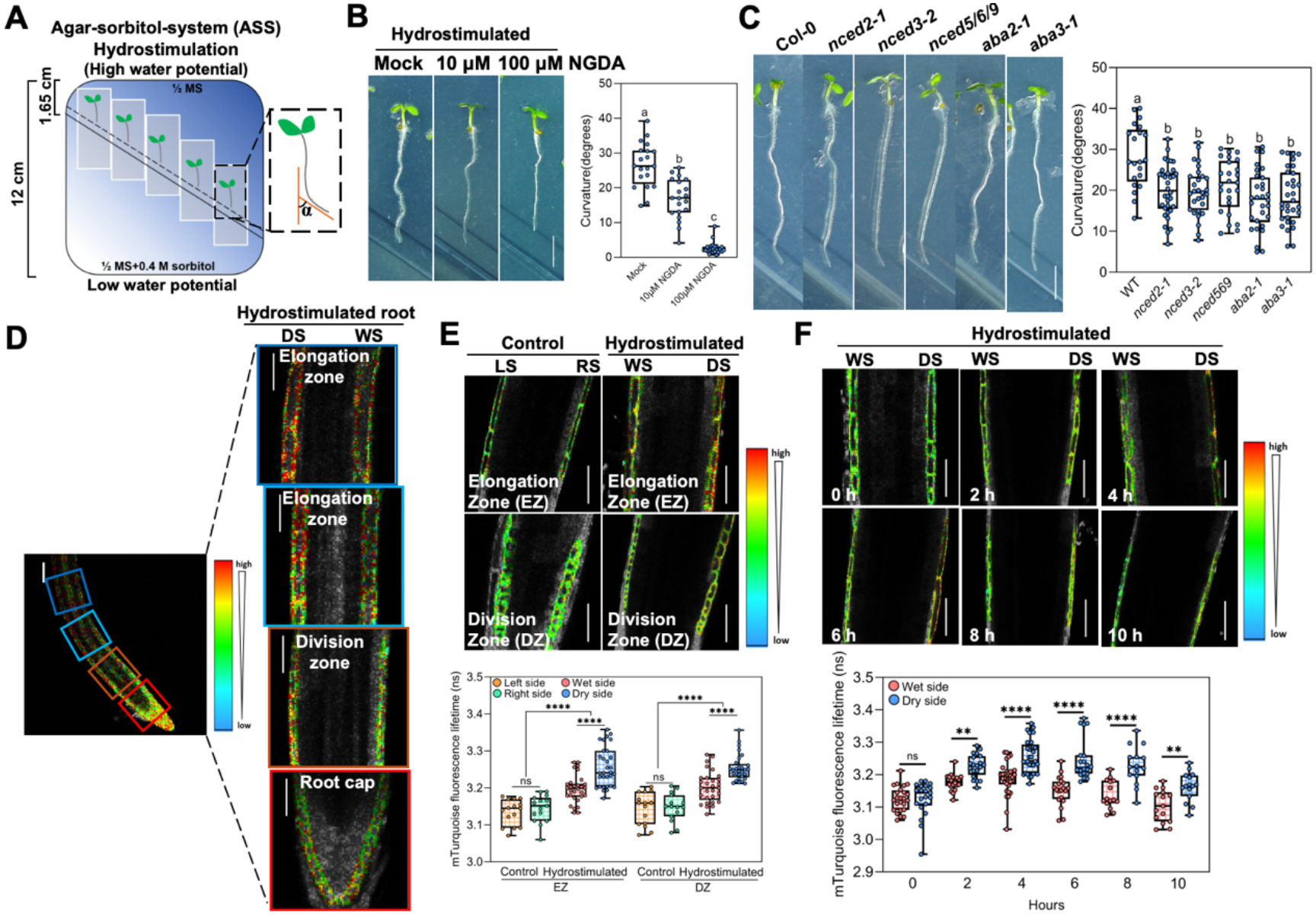
Asymmetric ABA distribution in root cortical cells upon hydrostimulation. (A) A schematic illustration of the agar-sorbitol system (agar-on-slide method) for assessing root hydrotropism. The system is detailed in the ‘Materials and methods’ section. (B) Representative images and root curvature responses of Arabidopsis wild-type (WT) Col-0 under hydrotropic treatments in the absence (mock) and presence of 10 µM and 100 µM of the ABA biosynthesis inhibitor NGDA. Five-day-old seedlings were transferred to different hydrostimulated media and photographed 8 h after treatment. Data are presented as box plots showing original data points of root curvature degrees. Statistical analysis was performed by one-way ANOVA followed by Tukey’s multiple comparison test (different letters indicate significant differences between mutants, *P* < 0.05). Scale bar, 5 mm. (C) Representative images and root curvature responses of ABA biosynthesis mutants upon root hydrostimulation. Data are presented as box plots with original data points. Statistical analysis was performed by one-way ANOVA followed by Tukey’s multiple comparison test (different letters indicate significant differences between mutants, *P* < 0.05). Scale bar, 5 mm. (D) Representation FLIM images showing ABA asymmetry in the DS and WS of root cells from the cap, division and elongation zone upon hydrostimulation. Scale bars, 50 μm. (E) Representation FLIM images and data of five-day-old Arabidopsis seedlings expressing the ABA sensor show the changes of ABA levels on the high-water potential side (WS) and the lower water potential side (DS) of root cells from both division (DZ) and elongation zone (EZ). The roots without hydrostimulation treatment were included as control showing the left (LS) and right side (RS) as respective control for the WS and DS in hydrostimulation treatments. Data are presented as box plots with original data points. Statistical analysis was performed by two-way ANOVA followed by Sidak’s multiple comparison test (\*\*\*\**P* < 0.0001, ns, not significant). The overall difference between control and hydrostimulation is determined (\*\*\*\**P* < 0.0001). Scale bars, 50 μm. (F) Representation FLIM images and data showing the changes of ABA levels in Tao3cyto-expressing root cells from DZ or EZ at different timepoints after hydrostimulated treatment (0, 2, 4, 6, 8, 10 h). The fluorescence lifetime values are presented as box plots with all data points. Statistics were performed using two-way ANOVA followed by Sidak’s multiple comparison test within the same time point (\*\*\*\**P* < 0.0001, \*\**P* < 0.01, ns, not significant). Scale bars, 50 μm.

To visualize endogenous ABA dynamics with cellular resolution, we utilized the ABA sensor ABAleon2.1_Tao3_cyto_ (Tao3_cyto_) (Zhou et al., 2021; Wang et al., 2022). Hydrostimulation for 5 hours triggered a global increase in cellular ABA, but notably, ABA accumulation was significantly higher on the dry side (DS) of the root meristematic and elongation zones compared to the wet side (WS) (Figure 1D and 1E). In comparison, there was no significant difference in ABA levels between the left side (LS) and right side (RS) of root cells under control conditions (Figure 1E). This asymmetry was detectable as early as 1 hour post-stimulation and peaked at 4 hours (Figure 1F and S2). These data demonstrate that an asymmetric ABA gradient is a hallmark of the root hydrotropic responses.

### Elevated [Ca^2+^]_cyto_ intensifies root hydrotropism in an ABA-dependent manner

Cytosolic Ca^2+^ acts as a rapid signal in stress responses. To determine if the observed ABA asymmetry is linked to Ca^2+^ signaling, we manipulated Ca^2+^ homeostasis pharmacologically. Treatment with cyclopiazonic acid (CPA), a specific inhibitor of ER-type IIA Ca^2+^-ATPases (ECAs) (Liang and Sze, 1998), significantly enhanced root curvature compared to controls (Figure 2A). In contrast, the plasma membrane Ca^2+^ channel inhibitor LaCl_3_ (Rosales and Brown, 1992; Chen et al., 2014) and the PLC inhibitor neomycin (Thor and Peiter, 2014; Zhao et al., 2020) had no such effect (Figure 2A). Strikingly, CPA treatment intensified the asymmetric distribution of ABA, resulting in a steeper gradient between the DS and WS (Figure 2B and 2C).

**Figure 2.**
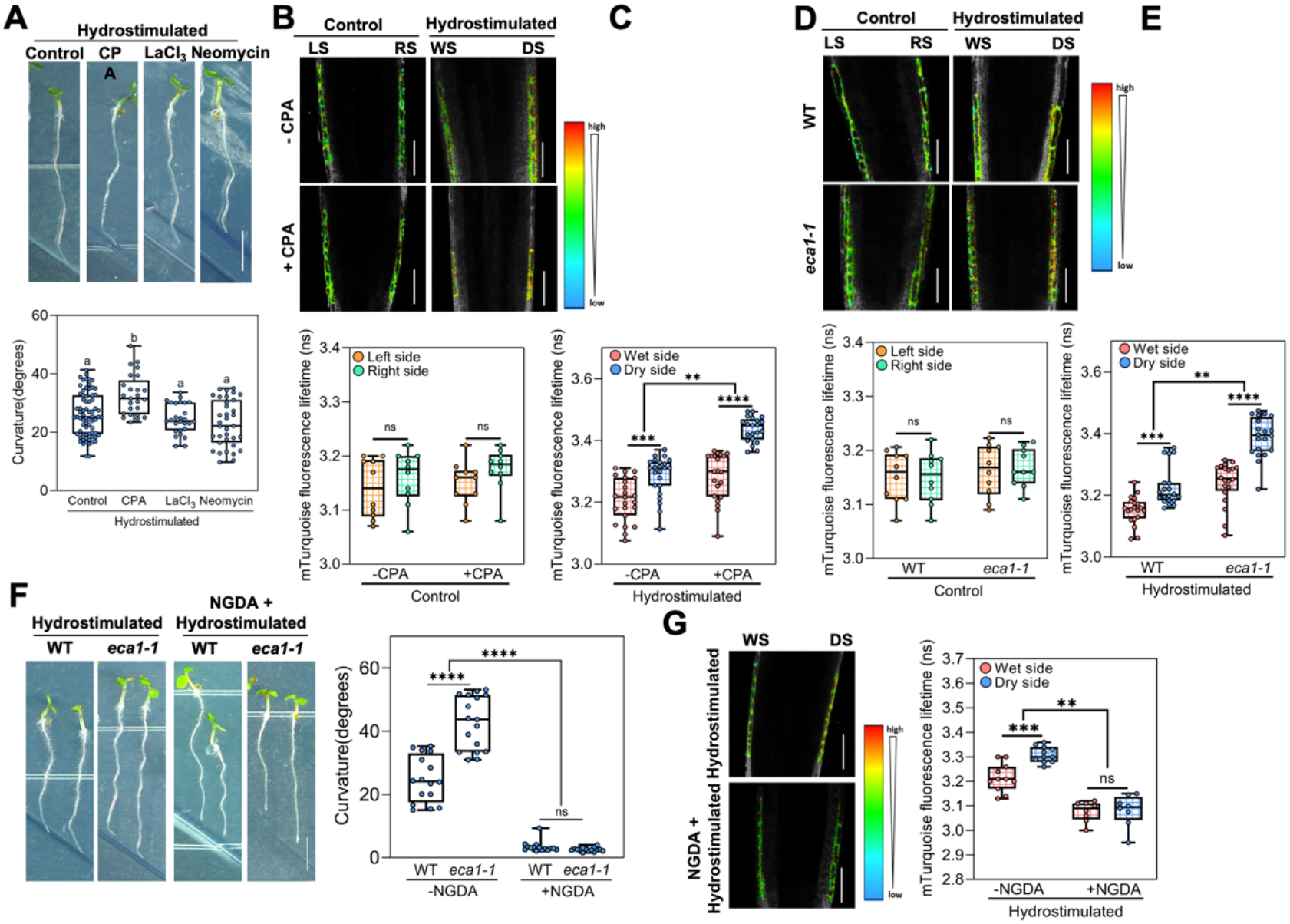
Elevation of [Ca^2+^] augments root hydrotropism and difference in ABA concentration. (A) Representative images and root curvature responses of Arabidopsis seedlings treated with hydrostimulation in the absence (control) or presence of [Ca^2+^]cyto inhibitors, CPA (10 μM), LaCl3 (50 μM), neomycin (10 μM). Data are presented as box plots with original data points. Statistical analysis was performed by one-way ANOVA followed by Tukey’s multiple comparison test (different letters indicate significant differences between treatments, *P* < 0.05). Scale bar, 5 mm. (B) Representation FLIM images and data of Tao3cyto-expressing roots show the changes of ABA level in hydrostimulated root cells from DZ or EZ at WS and DS in the absence and presence of CPA (10 μM). Non-hydrostimulated root cells from both LS and RS in the absence and presence of CPA are grouped under control. Scale bars, 50 μm. (C) FLIM data from (B) where the DS from DZ was normalized to the corresponding WS were plotted to show the effect of CPA. Students’ *t* test was performed to compare the normalized data (*P* value was indicated above the dataset). (D) Representation FLIM images and data of Tao3cyto-expressing lines in WT and *eca1-1* mutant background showing differed ABA concentrations in root cells from DZ or EZ triggered upon hydrostimulation. Scale bars, 50 μm. (E) FLIM data from (D) where the DS from DZ was normalized to the corresponding WS were plotted to show the effect of ECA1. Students’ *t* test was performed to compare the normalized data (*P* value was indicated above the dataset). For B and D, data are shown as box plots representing all data points. Statistical analysis of the original data was performed using two-way ANOVA followed by Sidak’s pairwise multiple comparison test within the dame chemical treatment (B) or the same genotype (D) (\*\*\*\**P* < 0.0001, \*\*\**P* < 0.001, ns, not significant). The overall differences between CPA treatment (B) or genotypes (D) were also indicated (\*\**P* < 0.01). (F) Representative images and root curvature phenotypes of WT Col-0 and the *eca1-1* mutant under hydrotropic treatments in the absence and presence of the ABA biosynthesis inhibitor NGDA (10 μM). Data are presented as box plots with all data points. Statistical analysis was performed using two-way ANOVA followed by Sidak pairwise multiple comparison test (\*\*\*\**P* < 0.0001; ns, not significant). General difference between NGDA treatments was determined (\*\*\*\**P* < 0.0001). Scale bar, 5mm. (G) Representation FLIM images and data of Tao3_cyto_-expressing roots show the changes of ABA level in hydrostimulated root EZ or DZ cells at both WS and DS triggered upon hydrostimulation in the presence of NGDA (10 μM). Data are shown as box plots representing all data points. Statistical analysis was performed using two-way ANOVA followed by Sidak pairwise multiple comparison test (\*\*\**P* < 0.001, ns, not significant). General difference between NGDA treatments was determined (\*\**P* < 0.01). Scale bars, 50 μm.

Consistent with the pharmacological data, the *eca1-1* mutant (defective in the ER Ca^2+^ pump that is targeted by CPA) exhibited both enhanced root curvature and amplified ABA asymmetry (Figure 2D-2F). Furthermore, cotreatment of hydrostimulated roots with NGDA abolished the increased root curvature in both WT and the *eca1-1* mutant (Figure 2F). In addition, NGDA treatment resulted in similarly low ABA levels in both WS and DS (Figure 2G). Previous results have shown elevated [Ca^2+^]_cyto_ signals in *eca1* root upon hydrostimulation (Shkolnik et al., 2018). Indeed, calcium imaging using the *eca1-1* mutant expressing the cytosolic Ca^2+^ indicator YC3.6 revealed enhanced and sustained [Ca^2+^]_cyto_ signals in root tip and part of the root division cells (Figure S3), which is consistent with the increased root curvature phenotype in the *eca1-1* mutant. These results together support that elevated [Ca^2+^]_cyto_ increases root hydrotropism by promoting asymmetric ABA accumulation.

### CPK2 is a negative regulator of hydrotropic sensitivity and ABA asymmetry

CPKs are integral components in calcium signaling that often interconnect with ABA signaling pathway during stress responses (Zhu et al., 2007; Zhang et al., 2020; Dekomah et al., 2022). We recently show that CPK2/6/11 act jointly with ECA for regulation of plant osmosensitivity (Liang et al., 2025). To identify the calcium sensors translating [Ca^2+^]_cyto_ signatures into the hydrotropic response, we screened *cpk* mutants. While the *miz1* mutant is hydrotropically impaired (Shkolnik et al., 2018), the *cpk2* mutant, among other *cpk* mutants, displayed a notably enhanced root curvature, mirroring the *eca1* phenotype (Figure 3A and Figure S4A). Calcium imaging revealed that unlike its behavior in osmotic stress induced calcium signaling in root maturation tissues, the *cpk2* mutant displayed elevated [Ca^2+^]_cyto_ in root tips upon root hydrostimulation (Figure S3), pointing to an important role for CPK2 in root hydrotropism-induced calcium signalling. Two complementation lines expressing CPK2-GFP driven by its native promoter in the *cpk2* mutant background (*cpk2/CPK2pro-CPK2-GFP#1* and *cpk2/CPK2pro-CPK2-GFP#2*) showed root curvature responses similar to wild-type (Figure 3A), demonstrating a negative role of CPK2 in root hydrotropic sensitivity.

**Figure 3.**
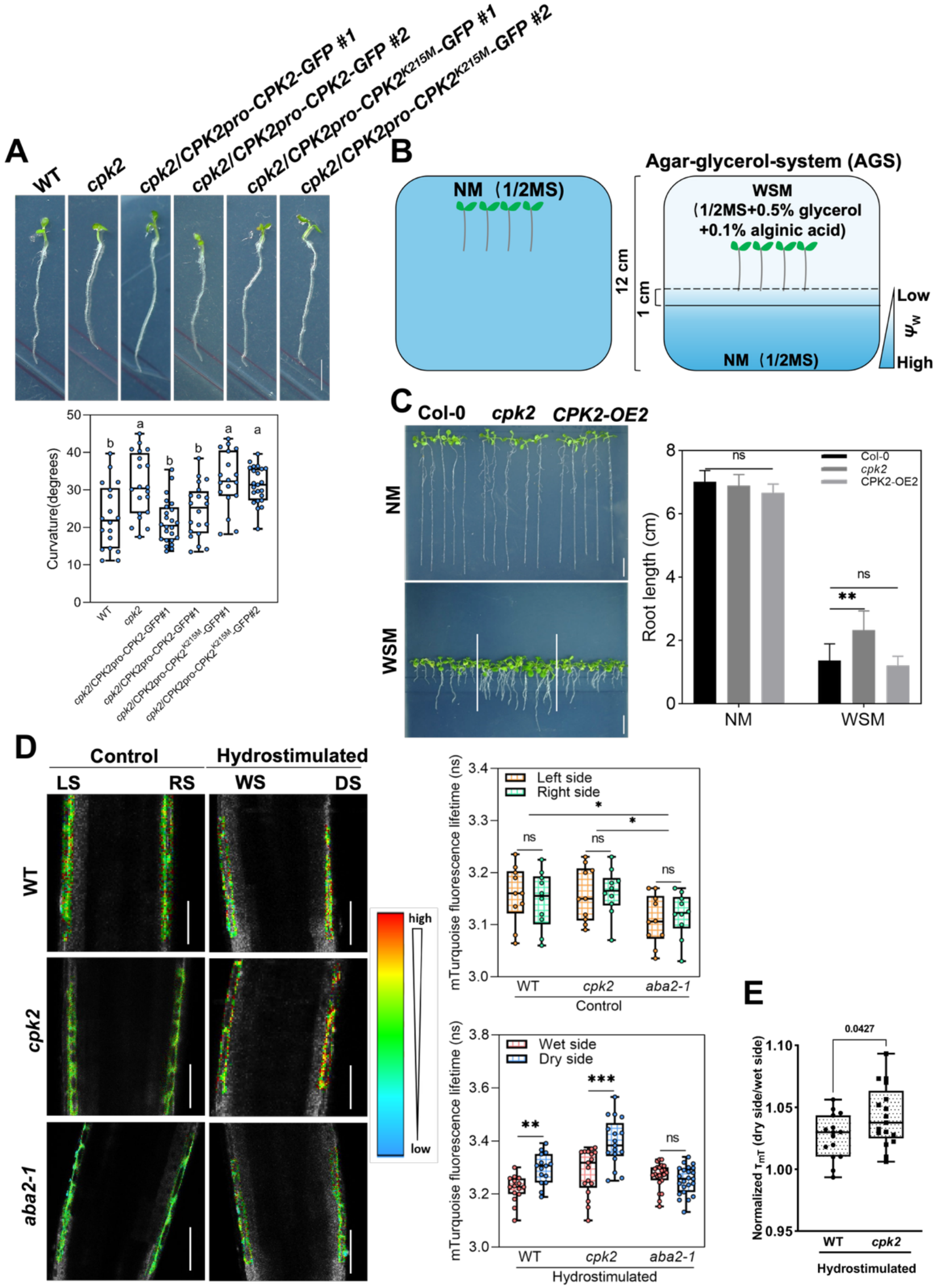
CPK2 acts negatively in root hydrostimulation sensitivity. (A) Representative images and root curvature phenotypes of Col-0 (WT), the *cpk2* mutant, and the CPK2 complementary lines expressing wild-type CPK2-GFP (*cpk2/CPK2pro-CPK2-GFP#1* and *cpk2/CPK2pro-CPK2-GFP#2*) or its kinase-dead version (*cpk2/CPK2pro-CPK2K215M-GFP#1* and *cpk2/CPK2pro-CPK2K215M-GFP#2*) upon root hydrostimulation. Data are presented as box plots showing original data points of root curvature degrees. Statistics was analyzed using one-way ANOVA followed by Tukey’s multiple comparison test (different letters indicate significant differences between genotypes, *P* < 0.05). Scale bar, 5mm. (B) Schematic diagram of the agar-glycerol system (AGS) for simulation of a water potential gradient in growth medium. The left image represents the control medium (NM), whereas the right image details the recipe for agar-glycerol hydrostimulated medium (WSM). (C) Representative images and root growth responses of Col-0, the *cpk2* mutant and *CPK2-OE2* in the NM or WSM medium. Data are means ± SD. Statistical analysis was performed by two-way ANOVA followed by Dunnett multiple comparison test between genotypes within the same treatment (\*\**P* < 0.01, ns, not significant). Scale bar, 5mm. (D) Representation FLIM images and data of ABA sensor-expressing lines in WT, *cpk2* and *aba2-1* mutant background showing altered ABA difference across root DZ or EZ cells triggered upon root hydrostimulation. FLIM data from hydrostimulated roots of WT and the *cpk2* mutant were normalized to the wet side and plotted to show the effect of CPK2. Data are shown as box plots representing all data points. Statistical analysis was performed by two-way ANOVA followed by Sidak’s pairwise multiple comparison test between different sides and genotypes under control condition (\*\*\**P* < 0.001, \*\**P* < 0.01, ns, not significant). General difference between genotypes under control condition was determined (\**P* < 0.05). Scale bars, 50 μm. (E) FLIM data from (D) where the DS was normalized to the corresponding WS were plotted to show the effect of CPK2. Students’ *t* test was performed to compare the normalized data (*P* value was indicated above the dataset).

As CPKs typically function as kinases, we suspected whether CPK2 functions in root hydrotropism depending on its kinase activity. We generated two complementary lines expressing a kinase-dead version of CPK2-GFP (*cpk2/CPK2pro-CPK2^K215M^-GFP#1* and *cpk2/CPK2pro-CPK2^K215M^-GFP#2*), both of which showed root curvature phenotype reminiscent of the *cpk2* mutant (Figure 3A), suggesting that the kinase activity is essential for CPK2-mediated root hydrotropism.

To further assess root elongation along a moisture gradient, we used an agar-glycerol system (AGS) (Figure 3B), initially designed for screening mutants with an altered hydrotropic response (Saucedo et al., 2012). The *cpk2* mutant exhibited longer primary roots than WT, while the CPK2 overexpression line *CPK2-OE2* showed no difference from WT (Figure 3C). In addition, *CPK2-OE2* exhibited a wild-type root curvature response, while *CPK2-OE2* and other overexpression lines showed reduced root growth similar to that of wild-type plants in the AGS assays (Figure S4B-S4D), suggesting a complex role for CPK2 in root hydrotropic responses. Moreover, *cpk2* roots expressing the ABA sensor exhibited notably amplified ABA asymmetry upon hydrostimulation compared to WT roots, whereas under control conditions, the ABA level did not change in either LS or RS in both *cpk2* and WT (Figure 3D and 3E). In comparison, the ABA biosynthesis mutant *aba2-1* expressing ABA sensor displayed generally lower ABA levels than WT plants under control condition, with similar endogenous ABA levels at both the WS and DS side upon root hydrostimulation (Figure 3D). These results identify CPK2 as a critical regulator that, like ECA1, normally restricts excessive ABA asymmetry and root curvature.

### CPK2 interacts with and phosphorylated MIZ1 at Ser25

To further investigate the function of CPK2 in hydrostimulation, we next examined the subcellular localization of CPK2 using both transient expression of CPK2-GFP and the complementary lines stably expressing CPK2-GFP. Despite the lack of transmembrane domain or recognized ER-targeting signals within it (Lu and Hrabak, 2002), co-expression of CPK2-GFP with the ER membrane marker CNX-RFP (Runions et al., 2006) revealed substantial overlap of fluorescent signals at the ER membrane network (Figure 4A). Moreover, staining of the *cpk2/CPK2pro-CPK2-GFP* seedlings with the ER-tracker resulted in significant fluorescent signal overlap under both control and hydrostimulated conditions (Figure S5), suggesting the consistent association of CPK2 with the ER membrane under both conditions.

**Figure 4.**
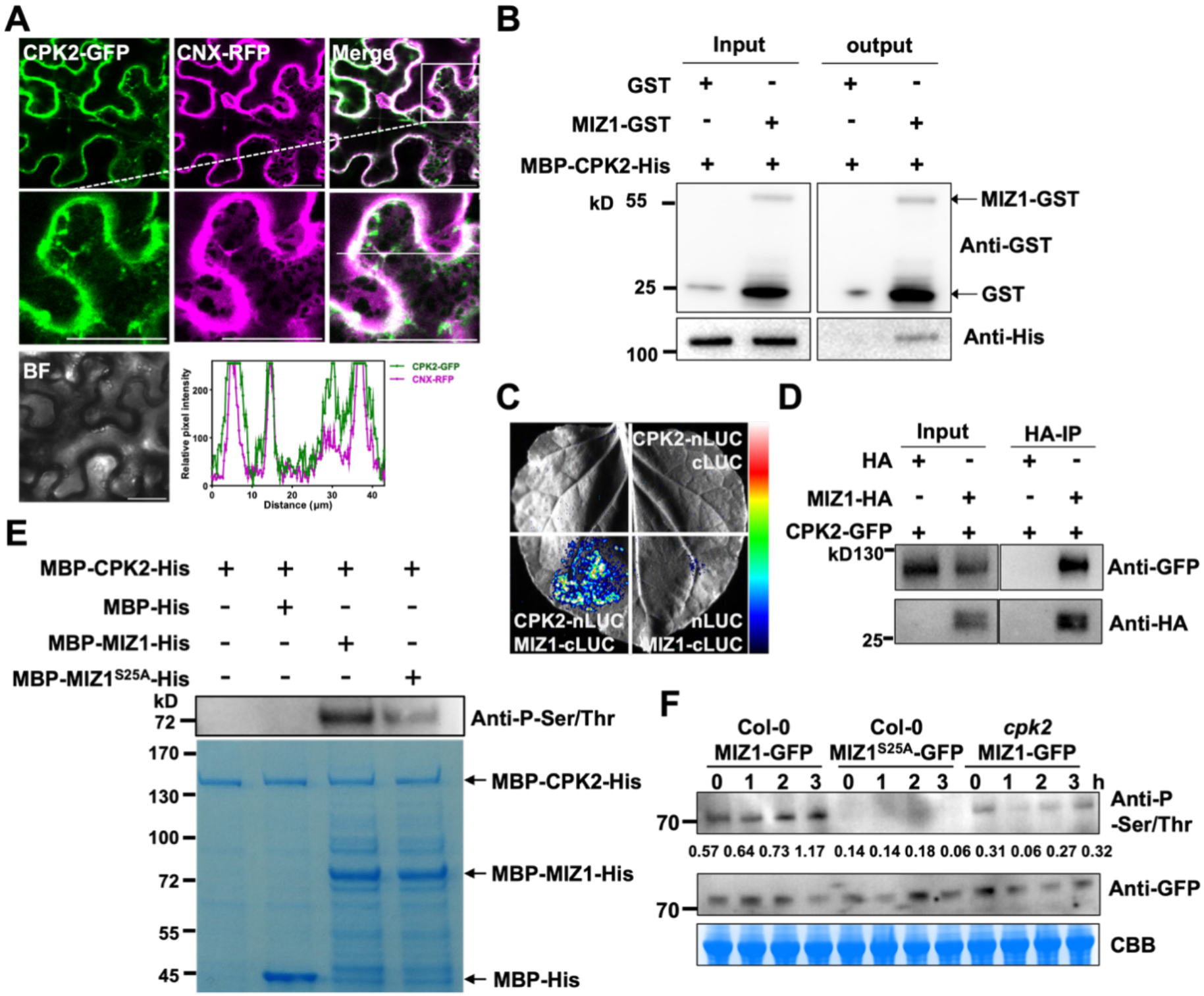
CPK2 interacts with and phosphorylates MIZ1at Ser25. (A) Representative images and intensity plot showing ER membrane localization. CPK2-GFP and the ER membrane marker CNX-RFP were co-infiltrated into tobacco leaf cells. Leaf samples were harvested 48 h after infiltration. Zoom-in images from area within the white box show co-localization of the GFP and RFP signals at the ER membrane network. BF, brightfield. Scale bars, 30 μm. (B) Pull-down assay showing the interaction between CPK2 and MIZ1 *in vitro*. CPK2 was fused to MBP-His and MIZ1 was fused to GST. CPK2 and MIZ1 were detected using anti-His and anti-GST, respectively. (C) CPK2 and MIZ1 interaction in the split-luciferase (Split-LUC) assay. CPK2-nLUC was co-expressed with cLUC or MIZ1-cLUC in tobacco leaves. nLUC and MIZ1-cLUC were co-expressed as a negative control. Luciferase images of tobacco leaves were captured 48 hours upon infiltration. The pseudo-color bar represents the range of luminescence, showing the intensity of the interaction from low (blue) to high (red). (D) Co-immunoprecipitation assay showed the interaction between CPK2 and MIZ1 *in vivo*. Agrobacterium containing CPK2-GFP and MIZ1-HA were co-infiltrated in tobacco leaves. The harvested tissues were incubated with HA-beads and anti-GFP and anti-HA were used to detect the presence of CPK2-GFP and MIZ1-HA, respectively. (E) *In vitro* phosphorylation assay showing the phosphorylation of MIZ1 by CPK2 at Ser25. Phospho-dead variant of MIZ1 was generated by mutation of serine residues at 25 to alanine. Recombinant purified MBP-CPK2-His was incubated with MBP-MIZ1-His, MIZ1 mutant, or MBP-His in a kinase reaction buffer. The presence of CPK and MIZ1 were shown by Coomassie Brilliant Blue stained gels. The phosphorylation level of MIZ1 was detected using an anti-phosphorylation (Ser/Thr) antibody. (F) *In vivo* phosphorylation assay showing reduced phosphorylation of MIZ1 in *Col-0/MIZ1^S25A^-GFP* and *cpk2/MIZ1-GFP* plants. MIZ1-GFP and MIZ1^S25A^-GFP expressing plants were root hydrostimulated for 1, 2, 3 h before sampled for protein extraction. Total protein extracts were immunoprecipitated using GFP-Trap beads. Phosphorylated MIZ1 was detected using an anti-P-Ser/Thr antibody. The relative MIZ1 phosphorylation levels normalized to the corresponding MIZ1-GFP or MIZ1^S25A^-GFP are shown. CBB staining was included as loading control.

Given the ER membrane localization of MIZ1 (Yamazaki et al., 2012) and the opposing phenotypes of *miz1* and *cpk2*, we next sought to determine if CPK2 acts in root hydrotropism through regulating MIZ1. *In vitro* pull-down assays showed that MBP-CPK2-His was specifically pulled down by MIZ1-GST, but not by the empty vector GST protein (Figure 4B), suggesting that CPK2 interacts with MIZ1 *in vitro*. Split-luciferase (Split-LUC) assays verified the interaction between CPK2 and MIZ1 *in vivo* with strong signals occurred only when co-expressing CPK2-nLUC and MIZ1-cLUC (Figure 4C). Further co-immunoprecipitation (Co-IP) assay in which CPK2-GFP fusion proteins were co-expressed with MIZ1-HA in tobacco leaves revealed co-precipitation of CPK2-GFP by MIZ1-HA but not by the empty HA control (Figure 4D). These results corroborated a direct physical interaction between CPK2 and MIZ1.

As a protein kinase, CPK2 relays signals through phosphorylating downstream effectors. To test if CPK2 directly targets MIZ1 for phosphorylation, we first predict potential phosphorylation sites within the MIZ1 protein using the plant PTM database (https://www.psb.ugent.be/webtools/ptm-viewer/) and the Group-based Prediction System web tool (http://gps.biocuckoo.cn/online.php). Predictions from both websites revealed a serine residue at 25 (Ser25) in MIZ1 as a putative phosphorylation site (Figure S6A and S6B) (Willems et al., 2019; Chen et al., 2023). The three-dimensional structure of the MIZ1 protein predicted by AlphaFold2 pinpointed Ser25 in the large cytosolic domain of MIZ1 (highlighted in red, Figure S6C) that could potentially be targeted by CPK2 (Jumper et al., 2021). *In vitro* kinase assays showed that CPK2 phosphorylated MIZ1, while the phosphonull variant MIZ1^S25A^, in which the serine residue was mutated to alanine (S25A) to mimic non-phosphorylation status of MIZ1, showed significantly reduced phosphorylation (Figure 4E). *In vivo* phosphorylation assays using transgenic plants expressing MIZ1-GFP showed that MIZ1-GFP phosphorylation increased 2-3 h after hydrostimulation (Figure 4F), consistent with MIZ1 phosphorylation occurring early in the hydrotropic response. Phosphorylation signals were reduced in wild-type Col-0 plants expressing the phosphor-deficient MIZ1^S25A^-GFP and in *cpk2* mutants expressing MIZ1-GFP, compared with Col-0 plants expressing MIZ1-GFP (Figure 4F). These results support an important contribution of Ser25 and CPK2 to MIZ1 phosphorylation during hydrostimulation. The residual phosphorylation signal detected for MIZ1^S25A^ (Figure 4E and 4F) suggests that additional sites in MIZ1 may also be phosphorylated.

### Phosphorylated MIZ1 at Ser25 competitively binds and inhibits ECA1 activity

Our recent study has demonstrated that three CPKs, CPK2/6/11, regulate plant osmosensitivity by directly phosphorylating the N-terminal domain of ECA1 (Liang et al., 2025). Given that MIZ1 is also known to associate with ECA1 to generate calcium signals (Shkolnik et al., 2018), we gathered if CPK2 and MIZ1 compete for interaction with ECA1. Split-LUC assays first confirmed that MIZ1, like CPK2, interacted specifically with the N-terminal but not the C-terminal domain of ECA1 (Figure S7A). To test for competition, we co-expressed CPK2-HA in leaves expressing the MIZ1-nLUC and ECA1-cLUC pair. The presence of CPK2-HA resulted in a notable reduction in luciferase intensity compared to controls (Figure S7B and S7C). Consistently, FRET assays revealed that while co-expressing ECA1-GFP and MIZ1-RFP decreased the GFP fluorescence lifetime, the addition of CPK2-HA reversed this effect, increasing the GFP fluorescence lifetime indicative of protein dissociation (Figure S7D and S7E). Furthermore, *in vitro* pull-down assays demonstrated that the addition of recombinant MIZ1-His decreased the association between CPK2 and ECA1 (Figure 5A). Collectively, these data indicate that CPK2 and MIZ1 compete for binding to ECA1.

**Figure 5.**
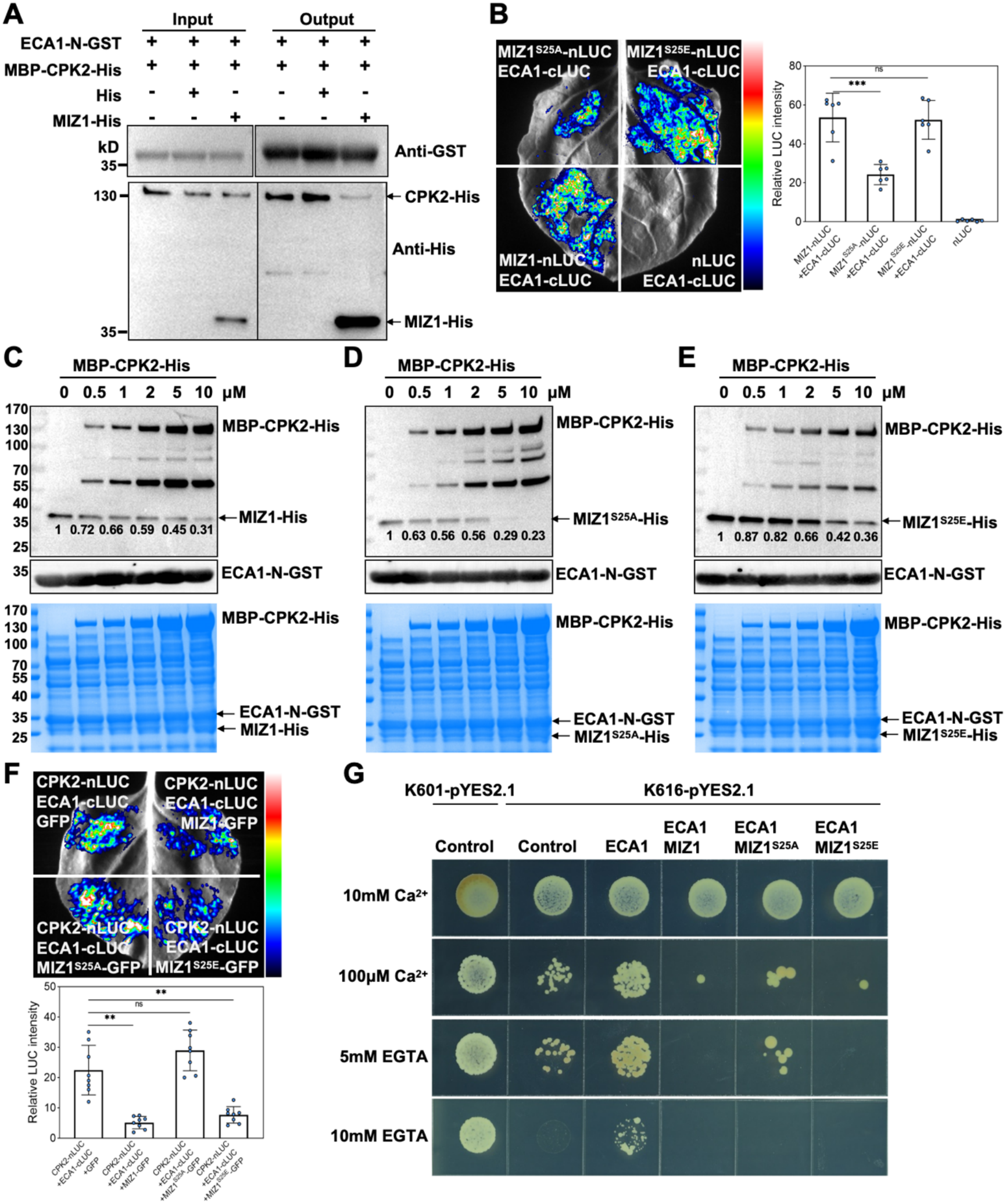
Phosphorylated MIZ1 competitively binds and inhibits ECA1 activity. (A) Pull-down assays showing inhibitory effect of MIZ1 on CPK2 and ECA1 interactions. CPK2 and MIZ1 were fused to MBP-His and His, respectively. The N-terminal region of ECA1 (1-70 aa, ECA1-N-GST) was fused to GST. CPK2 and MIZ1 were detected using anti-His and ECA1 was detected with anti-GST. (B) Representative images and quantification of luciferase intensities showing the effect of MIZ1 phosphorylation status on its interaction with ECA1. ECA1-cLUC was co-expressed with nLUC, MIZ1-nLUC, MIZ1^S25A^-nLUC or MIZ1^S25E^-nLUC in tobacco leaves. Relative LUC intensity was shown as bar charts representing mean ± SD (n = 6). Statistics were analyzed using one-way ANOVA followed by Dunnett’s multiple comparison test (\*\*\**P* < 0.001; ns, not significant). (C-E) *In vitro* competition assays showing gradient inhibition of CPK2 on ECA1 binding to MIZ1 and its phosphovariants. Fixed amounts of ECA1-N-GST and MIZ1-His (C), MIZ1^S25A^-His (D), or MIZ1^S25E^-His (E) were incubated in the presence of a gradient concentration of MBP-CPK2-His (0, 0.5, 1, 2, 5, 10 μM). MIZ1 retention was shown by the band intensity relative to that in the absence of MBP-CPK2-His (0 μM). (F) Representative images and quantification of luciferase intensities showing the effect of MIZ1 phosphorylation status on CPK2 and ECA1 interactions. Tobacco leaves were co-expressed with CPK2-nLUC and ECA1-cLUC in the presence of empty GFP (GFP), MIZ1-GFP, MIZ1S25A-GFP or MIZ1S25E-GFP. Relative LUC intensity was shown as bar charts representing mean ± SD (n = 6-7). Statistics were analyzed using one-way ANOVA followed by Dunnett’s multiple comparison test (\*\**P* < 0.01; ns, not significant). (G) Functional analysis of different phosphorylation of MIZ1-mediated ECA1 calcium pumping activity in yeast. The yeast strain K616 was transformed with the empty pYES2.1 vector (control), pYES2.1 containing ECA1, ECA1 with wild-type MIZ1, ECA1 with non-phosphorylated MIZ1^S25A^, or constitutively phosphorylated MIZ1^S25E^ and grown on medium (SD/-Ura) supplemented with Ca^2+^ (10 mM, 100 μM) or EGTA (5 mM, 10 mM) for 5 days. The strain K601 cells transformed with the empty pYES2.1 vector were included as the positive control.

Protein phosphorylation modifies the physical and chemical properties of proteins, thus influencing their subcellular localization, activities, stability, and interactions with other proteins (Xu et al., 2023; Zhang et al., 2023). To elucidate the functional significance of MIZ1 phosphorylation at Ser25, we first examined whether this modification alters its subcellular localization. The *miz1* complementary lines expressing GFP-tagged MIZ1 phosphorylation variants, WT MIZ1 (*miz1/MIZ1pro-MIZ1-GFP*), phosphonull MIZ1^S25A^ (*miz1/MIZ1pro-MIZ1^S25A^-GFP*), and phosphomimetic MIZ1^S25E^ (*miz1/MIZ1pro-MIZ1^S25E^-GFP*), showed consistent co-localization with an ER tracker under both control and hydrostimulated conditions (Figure S8). This suggests that phosphorylation at Ser25 does not influence MIZ1 localization to the ER membrane.

We next asked whether the phosphorylation status of MIZ1 regulates its interaction with ECA1. In split-LUC assays, ECA1 associated with the constitutively phosphorylated MIZ1^S25E^ in a strikingly enhanced manner compared to the non-phosphorylated MIZ1^S25A^ (Figure 5B), indicating that MIZ1 binds to ECA1 depending on its phosphorylation at S25. To quantitatively dissect the competition between CPK2 and the three MIZ1 variants for ECA1 binding, we next performed two reciprocal *in vitro* competition assays using purified recombinant proteins. First, we incubated fixed amount of ECA1 with each MIZ1 variant in the presence of a titrating CPK2 (0-10 μM). The fraction of MIZ1 retained on ECA1 gradually decreased with the increasing CPK2 amount, with significantly enhanced retention of phosphomimic MIZ1^S25E^-His compared to that of wild-type MIZ1-His and nonphophorylated MIZ1^S25A^-His (Figure 5C-5E). Specifically, fitting the relative MIZ1 retention against the titrating CPK2 yielded the apparent IC₅₀ for CPK2-mediated displacement of each MIZ1 variant, with the phosphomimic MIZ1^S25E^ being ∼2- and 6-fold more resistant to CPK2 displacement than the wild-type MIZ1 and the phospho-null MIZ1^S25A^, respectively (Figure S9A). Moreover, the reciprocal competition assay using fixed amount of CPK2 and ECA1 titrating each MIZ1 variant (0-40 μM) revealed marginal ability of WT MIZ1-His and MIZ1^S25A^ -His to displace CPK2 from ECA1 across the entire titration range, whereas MIZ1^S25E^ -His effectively reduced CPK2-ECA1 binding in a clear dose-dependent manner (Figure S9B-S9D). We further investigated this competitive *in vivo* using split-LUC assays and found that both MIZ1-GFP and MIZ1^S25E^-GFP significantly attenuated the CPK2-ECA1 interaction, while the presence of non-phosphorylated MIZ1^S25A^-GFP had little effect (Figure 5F). These results together demonstrate that CPK2 and MIZ1 compete for ECA1 binding, and that Ser25 phosphorylation stabilizes MIZ1 on ECA1 against CPK2-mediated displacement.

Given that MIZ1 negatively regulates ECA1, we next tested whether phosphorylation is involved in this inhibitory activity. In yeast complementation assays, the non-phosphorylated MIZ1^S25A^ variant was less potent at inhibiting ECA1 transport activity compared to either WT MIZ1 or the phosphomimetic MIZ1^S25E^ (Figure 5G). Together, these findings demonstrate that CPK2-mediated phosphorylation of MIZ1 at Ser25 is critical for MIZ1 binding to and inhibition of the ECA1 pump.

### Phosphorylation of MIZ1 at Ser25 is essential for its function *in planta*

To validate the biological significance of MIZ1 phosphorylation at Ser25 *in planta*, we generated *miz1* complementation lines expressing GFP- or HA-tagged wild-type, phosphonull (S25A), or phosphomimetic (S25E) variants of MIZ1 driven by the native *MIZ1* promoter. Protein expression analysis confirmed the expression of MIZ1^S25A^-GFP and MIZ1^S25E^-GFP in those lines (Figure S10). Hydrotropic assays revealed that the impaired root curvature of the *miz1* mutant was fully rescued by the expression of wild-type MIZ1-GFP (*miz1/MIZ1pro-MIZ1-GFP#1* and *miz1/MIZ1pro-MIZ1-GFP#2*) or the constitutively phosphorylated MIZ1^S25E^-GFP (*miz1/MIZ1pro-MIZ1^S25E^-GFP#1* and *miz1/MIZ1pro-MIZ^S25E^-GFP#2*) (Figure 6A). In contrast, lines expressing the non-phosphorylatable MIZ1*^S25A^* (*miz1/MIZ1pro-MIZ1^S25A^-GFP#1* and *miz1/MIZ1pro-MIZ1 ^S25A^-GFP#2*) failed to rescue the phenotype, exhibiting impaired root curvature indistinguishable from the *miz1* mutant (Figure 6A). This confirms that phosphorylation at Ser25 is indispensable for MIZ1-mediated hydrotropism.

**Figure 6.**
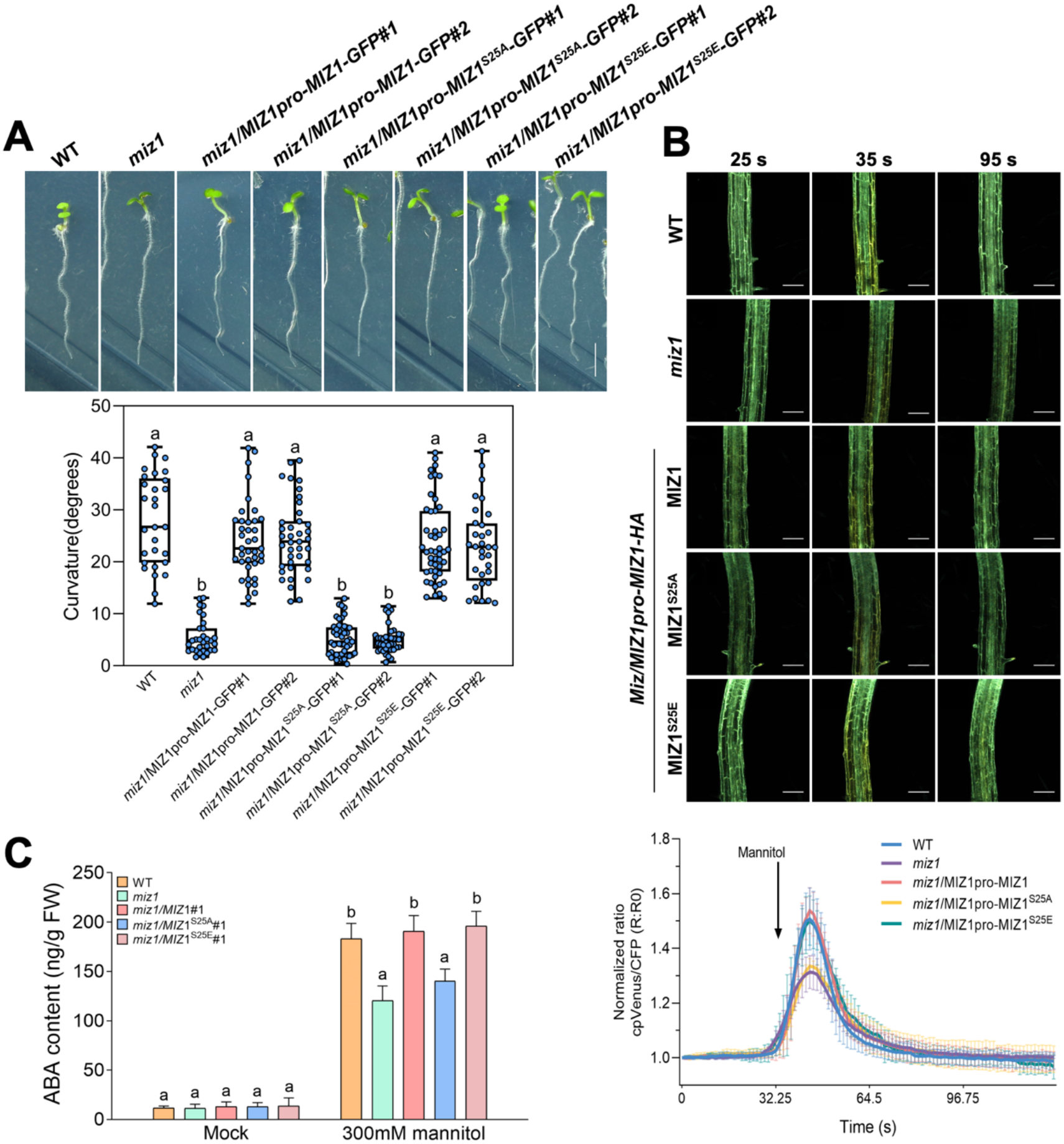
Phosphorylation of MIZ1 at Ser25 is essential for its function. (A) Representative images and root curvature data of Col-0 (WT), the *miz1* mutant and the MIZ1 complementary lines expressing wild-type MIZ1-GFP (*miz1/MIZ1pro-MIZ1-GFP#1*, *miz1/MIZ1pro-MIZ1-GFP#2*), non-phosphorylated MIZ1 (*miz1/MIZ1pro-MIZ1^S25A^-GFP#1*, *miz1/MIZ1pro-MIZ1^S25A^-GFP#2*) and constitutively phosphorylated MIZ1 (*miz1/MIZ1pro-MIZ1^S25E^-GFP#1*, *miz1/MIZ1pro-MIZ1^S25E^-GFP#2*) upon root hydrostimulation. Data are shown as box plots with original data points. Statistics was analyzed using one-way ANOVA followed by Tukey’s multiple comparison test (different letters indicate significant differences between genotypes, *P* < 0.05). Scale bar, 5 mm. (B) Representative images and normalized ratio values (ΔR:R0) of [Ca^2+^]_cyt_ changes in WT Col-0, *miz1*, and MIZ1-HA complementary lines expressing the Ca^2+^ sensor YC3.6 upon treatment with mannitol (400 mM). The arrow indicates the application of mannitol. The ratio graphs represent the average ± SD, n = 3. Scale bars, 100 μm. (C) Endogenous ABA levels in WT Col-0, *miz1*, and MIZ1-GFP complementary lines after mannitol treatment. Seven-day-old seedlings were treated with mannitol (300 mM) for 3 h and roots were harvested for ABA measurement. Data are mean ± SD. n = 3. Statistics were performed using two-way ANOVA followed by Tukey’s multiple comparisons test (different letters indicate significant differences between different genotypes within the same treatment, *P* < 0.05).

To mechanistically link this phosphorylation event to downstream signaling, we introduced the calcium sensor YC3.6 into the HA-tagged complementation lines. Treatment with mannitol triggered robust [Ca^2+^]_cyto_ transients in wild-type Col-0 and *miz1* lines complemented with MIZ1-HA (*miz1/MIZ1pro-MIZ1-HA*) or MIZ1^S25E^-HA (*miz1/MIZ1pro-MIZ1^S25E^-HA*) (Figure 6B). However, these calcium transients were severely abrogated in the *miz1* mutant and the phosphor-dead MIZ1^S25A^-HA lines (*miz1/MIZ1pro-MIZ1^S25A^-HA*) (Figure 6B). Similarly, hydrostimulation induced a notable elevation of calcium signaling within 1 hour in WT and functional complementation lines, but not in *miz1* or the MIZ1^S25E^-HA lines (Figure S11). Furthermore, mannitol-induced ABA accumulation was restored in lines expressing WT MIZ1 and MIZ1^S25E^, but remained significantly suppressed in the *miz1* mutant and the MIZ1^S25A^ lines (Figure 6C). These results together establish that MIZ1 phosphorylation at Ser25 is essential for generating Ca^2+^ transients and subsequent ABA accumulation required for the hydrotropic response.

### MIZ1 acts as the dominant effector in the CPK2-MIZ1-ECA1 module

To define the genetic hierarchy among the three components of this signaling module, we constructed double mutants (*miz1 cpk2* and *miz1 eca1*) and the triple mutant (*miz1 cpk2 eca1*). As established earlier, the *cpk2* and *eca1* single mutants displayed an enhanced hydrotropic response. However, introducing the *miz1* loss-of-function mutation into these backgrounds completely suppressed this phenotype. Both the double mutants and the triple mutant phenocopied the *miz1* single mutant, exhibiting abolished root hydrotropism (Figure 7A), pointing to that *MIZ1* acts epistatic to both *CPK2* and *ECA1*. Moreover, introducing the *cpk2* mutation into the *miz1/MIZ1pro-MIZ1^S25E^-GFP* lines resulted in root curvature responses that were reminiscent of *miz1/MIZ1pro-MIZ1^S25E^-GFP* and wild-type plants (Figure 7B), indicating that the phosphomimic S25E mutation bypasses the negative role of CPK2 in root hydrotropism. These results together support MIZ1 as the dominant downstream effector within the complex, essential for translating the regulatory inputs from CPK2 and ECA1 into the hydrotropic response.

**Figure 7.**
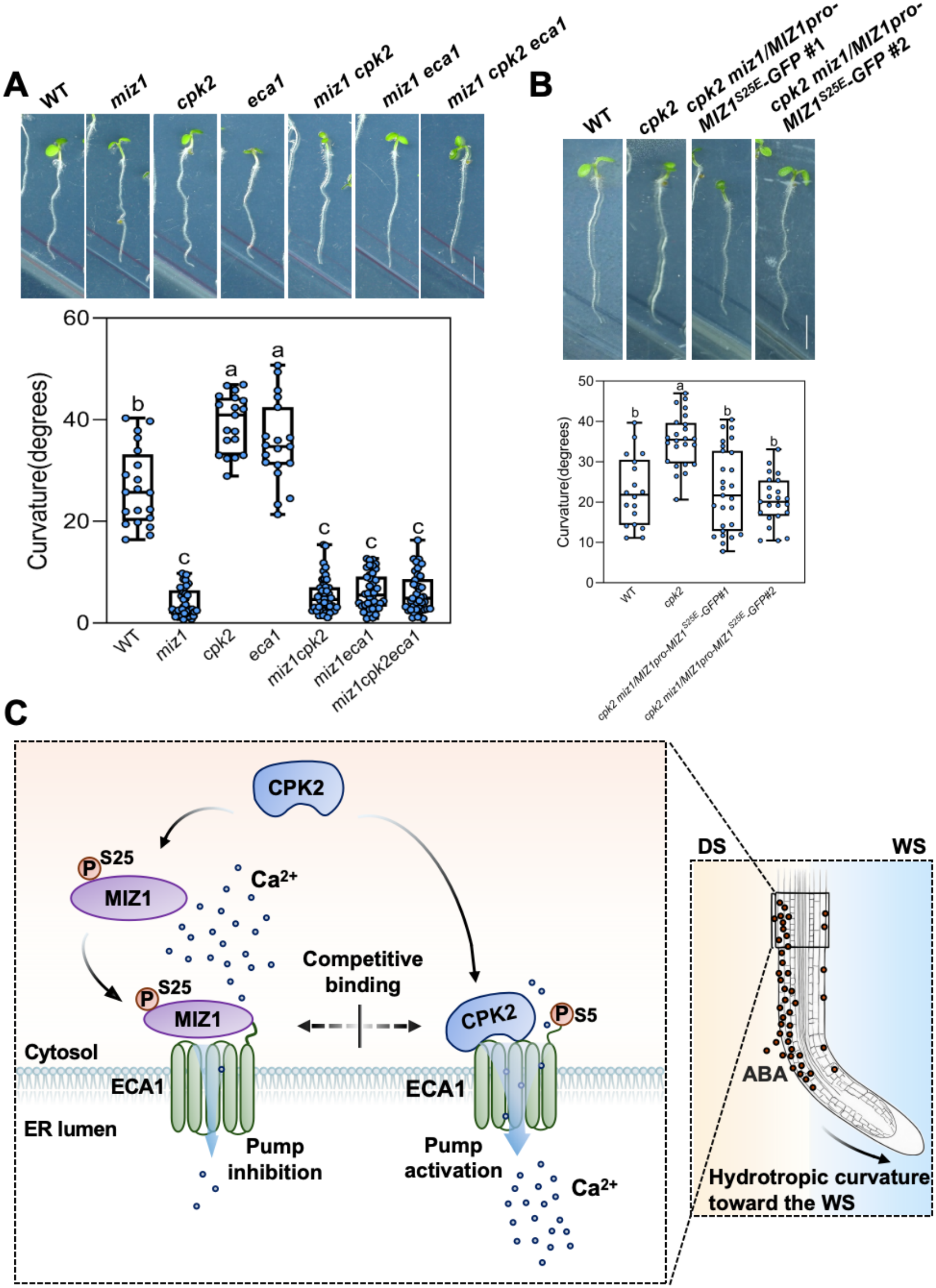
MIZ1 acts dominantly within the CPK2-MIZ1-ECA1 module during root hydrotropism. (A) Representative images and root curvature of Col-0 (WT), the single mutants *miz1*, *cpk2* and *eca1*, the double mutants *miz1 cpk2* and *miz1 eca1*, and the triple mutant *miz1 cpk2 eca1* upon root hydrostimulation. Data are presented as box plots with original data points. Statistics was analyzed using one-way ANOVA followed by Tukey’s multiple comparison test (different letters indicate significant differences between genotypes, *P* < 0.05). Scale bar, 5 mm. (B) Representative images and root curvature of Col-0 (WT), the single mutant *cpk2* and the MIZ1 complementary lines expressing the constitutively phosphorylated MIZ1 in the *cpk2 miz1* double mutant background (*cpk2 miz1/MIZ1pro-MIZ1^S25E^-GFP#1, cpk2 miz1/MIZ1pro-MIZ1^S25E^-GFP#2*) upon root hydrostimulation. Data are presented as box plots with original data points. Statistics was analyzed using one-way ANOVA followed by Tukey’s multiple comparison test (different letters indicate significant differences between genotypes, *P* < 0.05). Scale bar, 5 mm. (C) Working model for the CPK-MIZ1-ECA1 module linking Ca^2+^ signaling to ABA asymmetry during root hydrotropism. Upon root hydrostimulation, CPK2 phosphorylates MIZ1 at Ser25, enhancing MIZ1 binding to ECA1 and inhibition of ECA1-mediated Ca^2+^ uptake into the ER. In parallel, CPK2 directly phosphorylates ECA1 at Ser5, stimulating pump activity. CPK2 and MIZ1 also compete for binding to ECA1. The net effect of these interactions on the ER Ca^2+^ uptake is proposed to shape cytosolic Ca^2+^ signaling under hydrostimulation and contribute to the subsequent accumulation of ABA on the dry side of the root as it bends toward moisture. DS, dry side; WS, wet side.

## Discussion

Plants continuously adjust root growth trajectories in response to environmental heterogeneity, including gradients in light, gravity and soil water availability (Karlova et al., 2021). As the tissue in direct contact with the soil, roots employ hydrotropism to direct growth toward moisture, a response essential for survival under water-limiting conditions (Eapen et al., 2005). Although several signaling components governing this process have been identified (Uzilday et al., 2024), how these signals are functionally integrated has remained unclear. This study identifies a CPK2-MIZ1-ECA1 module that coordinates cytosolic calcium signatures and the asymmetric ABA distribution during root water tracking. Similar to apical phototropic growth (Wang et al., 2023), root hydrotropism is characterized by physiological asymmetry, including differential gene expression, Ca^2+^ signaling, and hormone distribution across the root tip (Orosa-Puente et al., 2018; Shkolnik et al., 2018; Chang et al., 2019). Although previous genetic and pharmacological studies established a general requirement for ABA in hydrotropism (Takahashi et al., 2002; Antoni et al., 2013; Miao et al., 2021), the spatial organization of ABA during this response has remained poorly understood. Using a sensitive FLIM-based ABA sensor, we show that hydrostimulation triggers an asymmetric accumulation of ABA across the root cortical cells, with preferential accumulation on the dry side of the meristematic and elongation zones (Figure 1). Increasing this asymmetry, either by pharmacologically with CPA treatment or genetically via the *eca1* mutation, markedly enhanced hydrotropic sensitivity (Figure 2), supporting a link between the magnitude of ABA asymmetry and the strength of the hydrotropic response.

ABA regulates root growth in a dosage-dependent manner. Given the high sensitivity of the ABA sensor (Zhou et al., 2021), the hydrostimulation-induced alterations in ABA levels likely fall within a range previously associated with stimulatory, rather than inhibitory, effects on cell division and root growth (Dietrich et al., 2017; Miao et al., 2021). Consistent with this, restricting ABA biosynthesis with NGDA reduced the number of meristematic cortical cells and overall cell division on both sides of the root (Figure S12), underscoring the importance of ABA for maintaining cell division during root hydrotropic response. The spatial correspondence between ABA accumulation and previously reported accumulation of cytokinin on the dry side (Chang et al., 2019) points to that these two hormonal pathways act together to support the differential growth underlying root curvature.

Our findings also help clarify the temporal relationship between Ca^2+^ and ABA signaling during hydrotropism. Asymmetric cytosolic Ca^2+^ signals appear within 40-80 min of hydrostimulation in the root elongation zone (Shkolnik et al., 2018), preceding the ABA asymmetry that occurs within hours (Figure 1F and S2). Both the *cpk2* and *eca1* mutants show elevated [Ca^2+^]_cyto_ in root tips upon hydrostimulation (Figure S3), together with amplified ABA asymmetry (Figure 2D and 3D). These observations are consistent with the CPK2-ECA1 regulatory hub that translates transient Ca^2+^ signals into a more sustained ABA gradient, a regulatory logic reminiscent of a mechanism recently described for plant osmosensing (Liang et al., 2025). The observation that NGDA suppressed cytosolic Ca^2+^ signals in both wild-type and the *eca1-1* mutant (Figure S3) further suggests that ABA may also feedback to influence Ca^2+^ signaling during this response, although the mechanism of this feedback remains to be defined.

We identified the calcium-dependent protein kinase CPK2 as a pivotal regulator of this machinery. CPK2 interacts with and phosphorylates MIZ1 at Ser25 (Figure 4), a modification associated with enhanced MIZ1 binding to and inhibition of ECA1 (Figure 5). Our previous work showed that CPK2 also directly phosphorylates and activates ECA1 (Liang et al., 2025). In the present study, the enhanced hydrotropic curvature and elevated [Ca^2+^]_cyto_ observed in the *cpk2* mutant, together with the inability of kinase-dead CPK2 to complement the hydrotropic phenotype (Figure 3A), indicate that CPK2’s competitive binding to ECA alone is not sufficient and that its kinase-dependent activity is essential for the in *vivo* function of CPK2.

Cell-free degradation assays showed that MIZ1 turnover was slower in *cpk2* extracts compared with wild-type, and the phospho-null MIZ1^S25A^ variant displayed reduced turnover (Figure S13). These results raise the possibility that Ser25 phosphorylation contributes to MIZ1 turnover. However, the temporal relationship between Ser25 phosphorylation, enhanced ECA1 association, and MIZ1 degradation has not been resolved *in vivo*. The lack of hydrotropic phenotype in *CPK2OE* plants could reflect Ca^2+^-dependent control of CPK2 activity, substrate saturation, compensatory regulation, or the opposing effects of CPK2 on MIZ1 and ECA1.

Genetic hierarchy analysis further supports a central role for MIZ1 within this module. While previous work placed MIZ1 upstream of CPA-induced Ca^2+^ signals (Shkolnik et al., 2018), our epistasis analysis shows that *miz1* mutations suppress the enhanced hydrotropic curvature of both *cpk2* and *eca1* mutants (Figure 7A). In addition, *cpk2 miz1* plants expressing *MIZ1^S25E^-GFP* phenocopy *miz1/MIZ1^S25E^-GFP* rather than the *cpk2* mutant (Figure 7B). These results indicate that MIZ1 is genetically required for the enhanced hydrotropic responses caused by loss of CPK2 or ECA1. Together with the biochemical data, they reflect MIZ1’s central role not only as a Ca^2+^ signature trigger at the root tip but also as the dominant phosphorylation target whose phospho-status tightly tunes Ca^2+^ extrusion through ECA1, a feedback architecture that precisely controls root hydrotropic response.

The presence of residual MIZ1 phosphorylation in both MIZ1^S25A^ variant and the *cpk2* mutant (Figure 4F) suggests additional kinases or phosphorylation sites contributes to MIZ1 regulation, consistent with recent reports of multisite phosphoregulation of MIZ1 (Ju et al., 2024). Nonetheless, the ability of phosphomimetic MIZ1^S25E^, but not the phosphodead MIZ1^S25A^, to complement the *miz1* mutant (Figure 6A) supports that Ser25 phosphorylation is required for MIZ1 function *in planta*. This contrasts with the previously reported negative regulation of MIZ1 via CPK4/5/6/11-mediated phosphorylation at Ser14/36 (Ju et al., 2024), suggesting that MIZ1 activity is shaped by multiple, potentially opposing, phosphorylation events depending on kinase identity and site.

MIZ1 has long been recognized as essential for root hydrotropism (Kobayashi et al., 2007). Our findings provide mechanistic insight into how phosphorylation of MIZ1 links its activity to Ca^2+^ and ABA asymmetry. We propose a working model in which asymmetric hydrostimulation generates an asymmetric Ca^2+^ and ABA signals across root cells through engaging the CPK2-MIZ1-ECA1 module (Figure 7C). Within this module, the Ca^2+^-dependent kinase CPK2 phosphorylates MIZ1 at Ser25, promoting MIZ1-ECA1 association and strengthening MIZ1-mediated inhibition of ECA1 activity. In parallel, CPK2-dependent phosphorylation of ECA1 at Ser5 can promote ECA1 pump activity (Liang et al., 2025). In addition to these phosphorylation-dependent effects, CPK2 and MIZ1 compete for binding to ECA1. We propose that the balance of these interactions modulates Ca^2+^ uptake into the ER, shaping the cytosolic Ca^2+^ signals that precede preferential ABA accumulation on the dry side of the root and curvature toward moisture. What initiates the Ca^2+^ asymmetry, how these regulatory inputs are coordinated across the root tip, and how changes in cytosolic Ca^2+^ contribute to ABA asymmetry remain open questions.

## Materials and methods

### Plasmid construction and Arabidopsis plant transformation

All constructs used in this study were generated using the In-Fusion cloning method and transformed into *Escherichia coli* DH5a. To generate transgenic plants overexpressing CPK2-GFP, the full-length coding sequence CDS of CPK2 fragments (1938 bp) was amplified by PCR and cloned into the modified pGWB505 vector under the control of the CaMV 35S promoter. For CPK2 complementary lines, a 1000-bp promoter region upstream of the TSS fused with the full-length CDS of wild-type CPK2 and its catalytically inactive variant CPK2^K215M^ were generated by site-directed mutagenesis and cloned into a modified pGWB504 vector. To generate MIZ1 complemented lines, a 944-bp promoter region of MIZ1 was fused in-frame with the full-length CDS of wild-type MIZ1 (*MIZ1pro-MIZ1-GFP* or *MIZ1pro-MIZ1-HA*) or its phosphorylated variants (*MIZ1pro-MIZ1*^S25A^*-GFP* or *MIZ1pro-MIZ1*^S25A^*-HA*, *MIZ1pro-MIZ1*^S25E^*-GFP* or *MIZ1pro-MIZ1*^S25E^*-HA*) and cloned into the pGWB504 vector.

All constructs were introduced into *Agrobacterium tumefaciens* (strain GV3101) and transferred into Arabidopsis plants (wild type Col-0 and corresponding mutants) by the floral dip method (Clough and Bent, 1998). Homozygous T3 transgenic lines were selected and used for further assays. The selected *MIZ1pro-MIZ1*^S25E^*-GFP#1* and *MIZ1pro-MIZ1*^S25E^*-GFP#2* lines were further crossed with *cpk2* and the stable F3 progenies were selected for genetic hierarchy analysis.

### Plant materials and growth conditions

The Arabidopsis T-DNA insertion mutants *eca1-1* (SALK_097881), *nced2-1* (SALK_090937), *nced3-2* (GK_129B08), *nced5* (GK_328D05), *nced6* (WiscDsLox356H02), *nced9* (SALK_033388), *aba2-1*(CS156), *aba3-1* (CS157), *bg1-2* (SALK_122533), *bg2-3* (SALK_134662.47.00.x), *ugt71c5* (CS25151), *cyp707a1* (SALK_069127), *cyp707a2* (SALK_072410), cyp707a3 (SALK_078170), *abcg25* (SALK_128873), *cpk1* (SALK_080155), *cpk2* (SALK_036166), *cpk10* (SALK_032021), *cpk11* (SALK_054495), *cpk28* (SALK_112540) and *cpk32* (GABI_824E02) were obtained from the *Arabidopsis* Biological Resource Center. The *miz1* (SALK_076560) was previously described (Miao et al., 2018; Li et al., 2020). The *abcg40* (SALK_005635) was kindly provided by Prof. Xiangzong Meng (He et al., 2019). The *cpk5* (SAIL_657_C06) was kindly provided by Prof. Juan Xu (Yang et al., 2020). The *cpk6* (SALK_025460) was kindly provided by Prof. Yuanqing Jiang (Zhang et al., 2020). The triple mutant *nced569* was generated by crossing the single mutants *nced5*, *nced6* and *nced9*. The triple mutant *cyp707a123* was generated by crossing the single mutants *cyp707a1*, *cyp707a2* and *cyp707a3*. The ABA sensor ABAleon2.1_Tao3_cyto_ (Tao3_cyto_) and calcium sensor YC3.6 lines in WT Col-0, *eca1* and *cpk2* mutants background were generated previously in our lab (Liang et al., 2025). The calcium sensor YC3.6 was introduced into *miz1* mutant and MIZ1 complementary lines (*miz1/MIZ1pro-MIZ1-HA*, *miz1/MIZ1pro-MIZ1^S25A^-HA*, and *miz1/MIZ1pro-MIZ1^S25E^-HA*) by the floral dip method. Homozygous T3 transgenic lines were selected and used for further osmotic stress and root hydrostimulation assay.

Seeds were surface sterilized and placed on Petri dishes containing ½-strength Murashige and Skoog (½MS) agar (0.8%, w/v) medium and incubated for 2 d at 4°C before transfer to 22°C for germination. To grow plants in the soil, 7-day-old seedlings grown on ½MS medium were transferred to nutrient-rich soil and grown in a greenhouse under long-day conditions (16-hour light/8-hour dark cycle) at 22℃.

*Nicotiana benthamiana* was used in this study. *N. benthamiana* seeds were planted in nutrient-rich soil and kept in growth chambers under long-day conditions (16-hour light/8-hour dark cycle) at 22℃. The tobacco plants were grown until 4-week-old before transformation.

### Agar-on-slide method for root hydrostimulation and imaging

The agar-sorbitol system was prepared as described previously with slight modifications (Takahashi et al., 2002). Briefly, sterilized slides were placed vertically and embedded in square petri dish filled with ½MS solid medium. The medium was cut diagonally using surgical blades and one half of the medium was removed. The empty half of the petri dish was subsequently refilled with ½MS medium supplemented with 400 mM sorbitol, resulting in two distinct media on each slide: one half contained ½MS medium (wet side, WS), and the other half contained ½MS medium with 0.4 M sorbitol (dry side, DS). Five-day-old seedlings were transferred onto the freshly prepared slides supplemented with or without chemicals (10 μM CPA, 10 μM NGDA or 100 μM NGDA) for vertical growth. The square plates were photographed 6 h after seedling transfer and the angle of deviation from the direction of gravity (0°) was quantified using ImageJ software.

For microscopic imaging, the slides were separated from the surrounding agar block with a miniaturized slide-based osmotic gradient. A coverslip was gently placed over the root tip. The slide, with the seedling still attached at its original position, was then directly transferred to the inverted confocal microscope (Nikon A1R) for imaging.

### The agar-glycerol system for root hydrostimulation

The agar-glycerol system was prepared as previously described (Eapen et al., 2003). Seeds were surface sterilized and gown on ½MS medium for 7 days and seedlings were transferred to the agar-glycerol medium and grown for 5 or 7 days. The plates were photographed and root length was measured using ImageJ.

### Transient expression assays in tobacco

For transient expression assays in tobacco, Agrobacterial GV3101 harboring the respective plasmids was cultured overnight at 28 ° C. Bacterial cells were pelleted by centrifugation and resuspended in infiltration buffer (10 mM MgCl₂, 100 μM acetosyringone, 10 mM MES, pH 5.6). The bacterial suspension was adjusted to an optical density at 600 nm (OD600) of 0.6 before transformation. For co-transformation, the bacteria suspension containing different constructs were mixed in a 1:1 or 1:1:1 ratio. The mixtures were infiltrated into leaves of 4-week-old tobacco plants using syringe infiltration. Fluorescence signals were observed using a confocal laser scanning microscope (Leica SP8) two days after infiltration.

### Confocal laser scanning microscopic analysis

Confocal imaging was performed using a Leica TCS SP8 confocal microscope equipped with a × 20 objective. CPK2-GFP was excited at 488 nm, CNX-RFP and the ER-tracker (Beyotime, C1041M) were excited at 561 nm. The fluorescence emission signals were captured at 500–550 nm for GFP and 570–620 nm for RFP/the ER-tracker. Post-acquisition image processing was performed using ImageJ software.

### Fluorescence lifetime Imaging Microscopy (FLIM)

For FLIM-based ABA measurement, five-day-old seedlings expressing the ABA sensor Tao3_cyto_ were transferred to the agar-sorbitol medium supplemented with or without 10 µM CPA or 100 µM NGDA for 6 h prior to imaging. FLIM recordings were performed as previously described (Zhou et al., 2021) using a Nikon A1R confocal microscope equipped with a PicoHarp time-correlated single-photon counting (TCSPC) module and a PDL800-D multichannel picosecond pulsed diode laser driver (PicoQuant, Berlin, Germany). Briefly, the donor mTurquiose of the sensor was excited with a 440 nm laser at a 20 MHz pulse frequency. Emissions were recorded at 482/35 nm by TCSPC until a count of at least 200 photons was reached in the brightest pixel, with a total count of at least 10,000 photons. For each measurement, 6-8 individual roots were imaged and recorded by FLIM. Approximately 2-4 regions of interest (ROIs) were analyzed per root.

For FLIM-based FRET assays, the donor ECA1-GFP was excited with a 485 nm laser at a 20 MHz pulse frequency. Emission was recorded at 510/35 nm by TCSPC until reaching a count of at least 100 photons (due to the generally low yield of GFP photons) in the brightest pixel. For each expression group, more than 12 cells from four leaves were imaged and recorded.

For FLIM-FRET analysis, only epidermal cells showing clear donor and acceptor fluorescence were included in the quantification. The FLIM data were analyzed as previously described using SymphoTime64 v2.0 (PicoQuant, Berlin, Germany) (Zhou et al., 2021).

### Split-LUC complementation assay

For the luciferase complementation imaging assays, the full-length CDS of CPK2, MIZ1 and its phosphorylation variants were amplified by PCR and cloned into pCambia1300-nLUC to obtain CPK2-nLUC and MIZ1/MIZ1^S25A^/MIZ1^S25E^-nLUC. The full-length CDS of MIZ1 and ECA1 were amplified by PCR and cloned into pCambia1300-cLUC to obtain MIZ1/ECA1-cLUC. The plasmids were transformed into *A. tumefaciens* GV3101 and co-infiltrated into tobacco leaves in different combinations. Luciferin (1 mM) was sprayed on the surface of the leaves two days after infiltration and incubated in dark for 5-10 min. The luminescence signals were subsequently detected by CCD imaging system (Tanon, 6100C). Split-LUC assays were repeated in at least three independent biological experiments with similar results.

### Protein expression and purification

Plasmids of recombinant proteins were transformed into *E. coli* BL21 (DE3) strain. A single clone of each transformant was selected and incubated in 5 ml of LB liquid medium supplemented with corresponding antibiotics at 37°C for 12 hours and then transferred to 100 ml of LB liquid medium with corresponding antibiotics at 37°C for 2 to 4 hours until the OD_600_ reached 0.6. Unless otherwise indicated, recombinant proteins were expressed in *E. coli* with 0.1 mM isopropyl-d-thiogalactopyranoside (IPTG) for 12-16 hours at 16°C. For His-tagged proteins, the empty vector pET28a-His was used as a negative control to express the His tag alone. GST- and His-tagged recombinant proteins were purified using GST mag-beads (BBI, catalog no. C650031) and His mag-beads (BBI, catalog no. C650033) according to manufacturer’s instructions.

### Pull-down assay

For GST pull-down assays, CPK2 fragment was fused with MBP-His. MIZ1 and ECA1 fragments were fused with GST. For ECA1-GST protein purification, the N-terminal of ECA1 (1-70 aa) was used due to its hydrophilic nature and potential to mediate protein-protein interactions (Liang et al., 2025). Two micrograms of MBP-CPK2-His protein were incubated with 1.5 μg of MIZ1-GST or ECA1-N-GST in the absence and presence of MIZ1-His and immunoprecipitated by GST beads at 4°C for 1 h. The beads were collected with a magnetic stand, washed four times with phosphate-buffered saline buffer and eluted with 10 mM reduced glutathione. The proteins were separated by SDS-polyacrylamide gel electrophoresis (PAGE) and immunoblotted with anti-His (MBL), anti-GST (Beyotime Biotechnology).

For quantitative competition assays, a fixed concentration of ECA1-N-GST and MIZ1-His, MIZ1^S25A^-His, or MIZ1^S25E^-His (1:1 ratio) was incubated in the presence of a serial concentration of MBP-CPK2-His (0, 0.5, 1, 2, 5, 10 μM) at 4°C for 1 h. For MIZ1 titration, fixed amount of ECA1-N-GST and MBP-CPK2-His were incubated in the presence of a gradient concentration of MIZ1-His, MIZ1^S25A^-His, or MIZ1^S25E^-His (0, 2, 5, 15, 30, 40 µM). The relative band intensities were quantified using ImageJ with the intensity in the absence of MBP-CPK2-His (0 μM) being set to 1. The relative intensities were fitted against the gradient CPK2 concentrations and the CPK2 concentration required to reduce MIZ1-ECA1 binding by 50% (IC_50_) was calculated using a nonlinear fit method, [inhibitor] vs. response (three parameters), in GraphPad Prism 10.

### Co-immunoprecipitation assay (Co-IP)

For detection of the *in vivo* interaction of CPK2 and MIZ1, the CDS of CPK2 was cloned into pGWB505 vector to obtain 35S::CPK2-GFP. The CDS of MIZ1 was cloned into the pGWB414 vector to obtain 35S::MIZ1-HA. CPK2-GFP and MIZ1-HA were transformed into GV3101 cells. The empty vector pGWB414-HA was used as a negative control to express the HA tag alone. Tobacco leaves from three-week-old soil-grown plants were hand-infiltrated with different pairs of *A. tumefaciens* carrying indicated vectors. Leaf samples were harvested after 2 days of inoculation and subjected to liquid nitrogen grinding, homogenization with IP buffer (50 mM Tris-HCl, PH 7.5, 150 mM NaCl, 0.5 mM EDTA, 0.5% Trixton-X 100, protease inhibitor cocktail). The samples were extracted on ice for 1 h and then centrifuged at 12,000*g* for 10 min at 4°C. The supernatants were collected and incubated with anti-HA mAb-magnetic beads (MBL) gently shaking on a rocker overnight at 4°C. The beads were collected and washed three times with washing buffer (50 mM Tris-HCl, PH 7.5, 150 mM NaCl, 0.5 mM EDTA, 0.5% Trixton-X 100). The immunoprecipitated proteins and input proteins were analyzed by immunoblotting using the indicated antibodies. Both anti-GFP (MBL) and anti-HA (Roche) antibodies were used at 1:5000 dilutions.

### *In Vitro* Phosphorylation Assay

For *in vitro* phosphorylation assay, MIZ1, MIZ1^S25A^ and CPK2 CDSs were amplified and cloned into the pET28a and pMAL-MBP-His vectors to obtain MIZ1-His, MIZ1^S25A^-His, MBP-CPK2-His. MBP-CPK2-His protein (1.5 μg) was incubated separately with 1.5 μg of MIZ1-His, MIZ1^S25A^-His in phosphorylation buffer (20 mM Tris-HCl (PH7.5), 5 mM MgCl_2_, 1 mM DTT, 1 mM CaCl_2_, 50 μM ATP, protease inhibitor cocktail, Protein phosphatase inhibitors) at 30° for 30min. The reaction was terminated by adding SDS loading buffer and incubating at 100° for 5 min. The reaction mixture was analyzed by immunoblotting with indicated antibodies. Anti-phosphoserine/threonine (ECM Biosciences) antibody was used at 1:1000 dilutions.

### *In vivo* phosphorylation assay

Transgenic Arabidopsis lines expressing *MIZ1pro::MIZ1-GFP* or *MIZ1pro::MIZ1^S25A^-GFP* in Col-0 background, and *cpk2/MIZ1pro::MIZ1-GFP* were grown vertically on ½MS agar plates for 5 days under controlled conditions. Seedlings were then subjected to hydrostimulation for the indicated time periods. Root tissues were harvested and homogenized in ice-cold protein extraction buffer containing 50 mM HEPES (pH 7.5), 150 mM KCl, 1 mM DTT, 0.4% (v/v) Triton X-100, 10% (v/v) glycerol, 1 × protease inhibitor cocktail, and 1 × phosphatase inhibitor cocktails. Lysates were cleared by centrifugation at 15,000 *g*, 10 min, 4°C). MIZ1-GFP was immunoprecipitated using anti-GFP magnetic beads (MBL). Immunoblotting was performed with an anti-GFP antibody (MBL) to assess total protein levels and with a phospho-Ser/Thr-specific antibody (ECM Biosciences) to detect phosphorylation.

### Yeast transformation, complementation and growth

The coding sequences (CDS) of ECA1 and MIZ1 were cloned into the pYES2.1 vector to generate pYES2.1-ECA1, pYES2.1-ECA1-(GGGGS)4-MIZ1, pYES2.1-ECA1-(GGGGS)4-MIZ1^S25A^, and pYES2.1-ECA1-(GGGGS)4-MIZ1^S25E^ for the expression of ECA1 or ECA1 fused with MIZ1 in yeast. The yeast strain K616 (kindly provided by Dr. Alex Costa) was then transformed with these plasmids, as well as the empty pYES2.1 vector, serving as a positive control. For complementation studies, single colonies were cultivated in SD-URA liquid medium, harvested, washed thrice with 10 mM EGTA, and diluted to an OD600 of 1.0. Seven microliters of serial ten-fold dilutions were spotted onto SD-URA plates supplemented with either 2% (w/v) galactose, 1% (w/v) raffinose, and 10 mM Ca^2+^, or 5 mM EGTA, or 10 mM EGTA. These plates were subsequently incubated at 30°C for three to five days to evaluate growth and complementation.

### Ca^2+^ imaging assay

Seeds of Arabidopsis wild-type and mutant expressing the FRET-based Ca²⁺ sensor YC3.6 were germinated and grown on ½ MS medium containing 1% sucrose, 0.6% agar (pH 5.7) for 5 day in a growth chamber under a long-day photoperiod of 16 hours light and 8 hours dark at 22°. For osmotic stress-triggered calcium transients, mannitol treatment and Ca^2+^ imaging was performed as previously described (Liang et al., 2025). Briefly, five-day-old seedlings were mounted on coverslips (40 x 24 mm) and incubated with control buffer (composed of ½ MS medium, pH 5.8) for 30 minutes before imaging. Ca^2+^ measurement was started once the control buffer was replaced by the buffer solution containing 400 mM mannitol. For calcium imaging, the Ca^2+^ sensor was excited with a 458 nm laser. CFP and cpVenus emissions were detected at 473-505 nm and 526-536 nm, respectively. For time-lapse analysis, CFP and YFP images were collected every 1.293 seconds.

For root hydrostimulation-triggered calcium imaging, five-day-old seedlings were subjected to the agar-sorbitol medium and the roots were imaged under CLSM at indicated time points. Both YFP and CFP images were obtained. The fluorescent signals were acquired across the entire image field. YFP fluorescence intensities (F) at 30 min, 60 min were normalized to the that before root hydrostimulation (F₀). At least three seedlings of each genotype were imaged at each time point. The experiment was repeated twice with similar results.

### ABA quantification by LC-MS/MS

Arabidopsis wild-type Col-0, *miz1*, and MIZ1-GFP complementary lines were grown on ½MS medium for 7 days under controlled conditions. Seven-day-old seedlings were transferred to ½ MS agar plates containing either 300 mM mannitol or an equivalent volume of mock solution (as control) and incubated for 3 hours before harvesting. Root tissues were collected, weighed, and extracted with 200 μL of cold extraction buffer (methanol: water: acetic acid= 80: 19: 1) containing 20 ng/mL of internal standard ABA-d6 (Toronto Research Chemicals). LC-MS/MS analysis was performed as previously (Zhou et al., 2021).

### Quantification of meristematic cell number

Five-day-old wild-type Arabidopsis seedlings were subjected to hydrotropic stimulation for 6h with or without 10 µM NGDA treatment. Root tips were stained with 10 µM propidium iodide for 10 min before subjected to CLSM analysis. Cortical cell numbers from the quiescent center to the elongation onset boundary in both WS and DS of bending roots were quantified using ImageJ.

### Cell-free degradation assay

For cell-free degradation assays using Arabidopsis plants, equal amount of 10-day-old Col-0 and *cpk2* mutant seedlings were harvested and finely ground in liquid nitrogen. Total protein was extracted using an extraction buffer composed of 50 mM Tris-HCl, pH 7.5, 150 mM NaCl, 0.5 mM EDTA, 0.5% Triton X-100, and a protease inhibitor cocktail. MIZ1-GST (20 μg) or its non-phosphorylated variant MIZ1^S25A^-GST, were incubated with 100 μl of plant protein extracts from Col-0 or the *cpk2* mutant in a reaction buffer containing 20 mM Tris-HCl, pH 7.5, 10 mM MgCl2, 1 mM DTT, and 1 mM ATP at 37°C for 30 minutes, with or without the addition of 50 μM MG132. The abundance of MIZ1/MIZ1^S25A^-GST was detected using SDS-PAGE analysis. Protein levels were quantified using ImageJ software.

### RNA Isolation and RT-qPCR Analysis

Total RNA was extracted from plants with ReliaPrep™ RNA Miniprep System (Promega) following the manufacturer’s protocols. For RT-qPCR analyses, total RNA was used for cDNA synthesis by NovoScript^®^Plus All-in-one cDNA Synthesis SuperMix (Novoprotein). The quantitative PCR analysis was performed using an Applied Biosystems 7500 real-time PCR system. The SYBR Green Master Mix (YEASEN) was used for reaction according to the manufacturer’s instruction. Arabidopsis *Actin2* (*AT3G18780*) and *GAPDH* (*AT1G13440*) were used as reference genes. The primer sequences for RT-qPCR are listed in Supplemental Table 1.

### Quantification and statistical analysis

Data are presented as box plots with original data points, or as mean ± standard error (SE) or standard deviation (SD). Statistics were performed using Students’ *t* test, one-way or two-way ANOVA followed by Sidak’s, Dunnett’s or Tukey’s multiple comparison test in Prism software (GraphPad Software, La Jolla, CA). Unless otherwise stated, all data shown in this manuscript are representative from at least three independent experiments.

## Author contributions

X.L., Y.Z. and J. L. conceived and designed the experiments. X.L. and Y. Z. performed the experiments. X.L., Y. Z. analyzed the data and wrote the manuscript together with J. L. W.X., J. L., and Y.Z. supervised the project. All authors reviewed and approved the manuscript.

## Funding and Acknowledgements

This work was supported by grants from the National Natural Science Foundation of China (32670964 and 32500248 to Y.Z.), Shenzhen Science and Technology Program (grant no. JCYJ20250604144037027 to Y.Z., SYSRD20250529112700001). The authors acknowledge the assistance of Shenzhen Key Laboratory of High-Efficiency Utilization of Light in Plants, SUSTech Core Research Facilities, the Instrument Analysis Center of Shenzhen University, and the Public Service Platform for Instruments and Equipment of Shenzhen University.

## Disclosure and competing interests statement

The authors declare that they have no conflict of interest.

## Data availability

All data and materials that support the findings of this study are included in the manuscript or in the Supplementary Materials.

## Notes

### Competing Interest Statement

The authors have declared no competing interest.

